# Integrated transcriptomic and microRNA analyses characterize embryonic and extraembryonic layers of porcine conceptuses during peri-implantation

**DOI:** 10.64898/2026.12.17.775042

**Authors:** Ty Montgomery, Weihong Gu, John Driver, Kiho Lee

**Affiliations:** Division of Animal Sciences, University of Missouri, Columbia, MO 65201, USA; Bond Life Sciences Center, University of Missouri, Columbia, MO 65201, USA; National Swine Resource and Research Center, University of Missouri, Columbia, MO 65201, USA

**Keywords:** Peri-implantation, microRNAs, Porcine Conceptus, Embryonic Disc, Extraembryonic Membranes

## Abstract

Peri-implantation is a critical yet understudied period of pregnancy, marked by rapid conceptus remodeling and high rates of pregnancy loss. Critical developmental processes rely upon distinct transcriptional profiles and post-transcriptional regulation for peri-implantation success. This study aimed to characterize transcriptomic and miRNA regulatory dynamics within the porcine conceptus during this period. Multiparous sows were artificially inseminated with semen from a boar constitutively expressing GFP. Conceptuses were collected 14 and 16 days after artificial insemination. Transverse dissections were made to separate the conceptus layers: embryonic disc (ED), trilaminar extraembryonic membranes (TEM), and trophoblast (TB). After bulk and small RNA sequencing, we performed differential expressions, microRNA-target prediction, and functional enrichment analysis. The mRNA sequencing revealed progressive lineage specialization, with the ED enriched for developmental and morphogenetic processes, whereas extraembryonic layers were associated with metabolism, transport, proliferation, and fetal-maternal interface functions. There were distinct miRNA expression profiles throughout the conceptus with 63% of identified microRNAs unique to individual layers across days 14 and 16 of pregnancy. We identified thousands of candidate regulatory interactions. Notably, *ssc-mir-146a*, *ssc-mir-452*, and *ssc-mir-217-1* had many above average correlation coefficients in the ED. Multiple miRNAs converged onto individual targets, including 13 miRNAs predicted to target the trophoblast lineage regulator, *CDX2*, in the embryonic disc. While the correlation distributions were broader across the extraembryonic layers, multiple miRNAs converged on targets genes associated with pluripotency and embryo development. Functional annotation of suppressed targets revealed layer-specific suppression of biological processes and pathways. Notably, processes involved in cytoskeletal organization and placental development were suppressed in the ED whereas stem cell differentiation and mesenchyme development were suppressed in the TB. Altogether, 88% of suppressed terms differed between embryonic and extraembryonic layers. These findings demonstrate that microRNAs function as lineage-specific filters that reinforce functional divergence of embryonic and extraembryonic tissues, providing mechanistic insight into post-transcriptional control of peri-implantation competence and conceptus viability.

**Lay Summary:** Peri-implantation is the time of early pregnancy which the conceptus (composed of the embryo and its supporting membranes) attaches to the uterus to begin exchanging nutrients between mother and offspring. Conceptus development is under the control of messenger RNA molecules (mRNAs). These molecules act as blueprints that are used to coordinate the growth and function of the conceptus. On the other hand, microRNAs are tiny RNA molecules that bind to mRNAs to degrade them, thus, modifying these blueprints. In this study, we investigated how these two types of molecules influence the formation and function of conceptus layers during peri-implantation in pigs. Evaluation of the most abundant mRNAs confirmed they contributed to processes involved in normal development, and we identified a shift from metabolic activity to structural development from day 14 to day 16 or pregnancy. Distinct microRNA profiles were present throughout the layers of the conceptus. Within each layer, multiple microRNAs were predicted to target individual mRNAs. Within the embryo, these microRNA-targeted mRNAs contribute to processes critical for development of the supporting membranes, and vice versa. Together, this study characterizes the transcriptional landscape associated with an important phase pig conceptus differentiation and provides insights into regulatory dynamics of peri-implantation development.

**Teaser Text:** Lineage-specific transcripts and microRNAs offer post-transcriptional filters to reinforce the functional divergence between the layers of the porcine conceptus during peri-implantation.

**Graphical Abstract:** 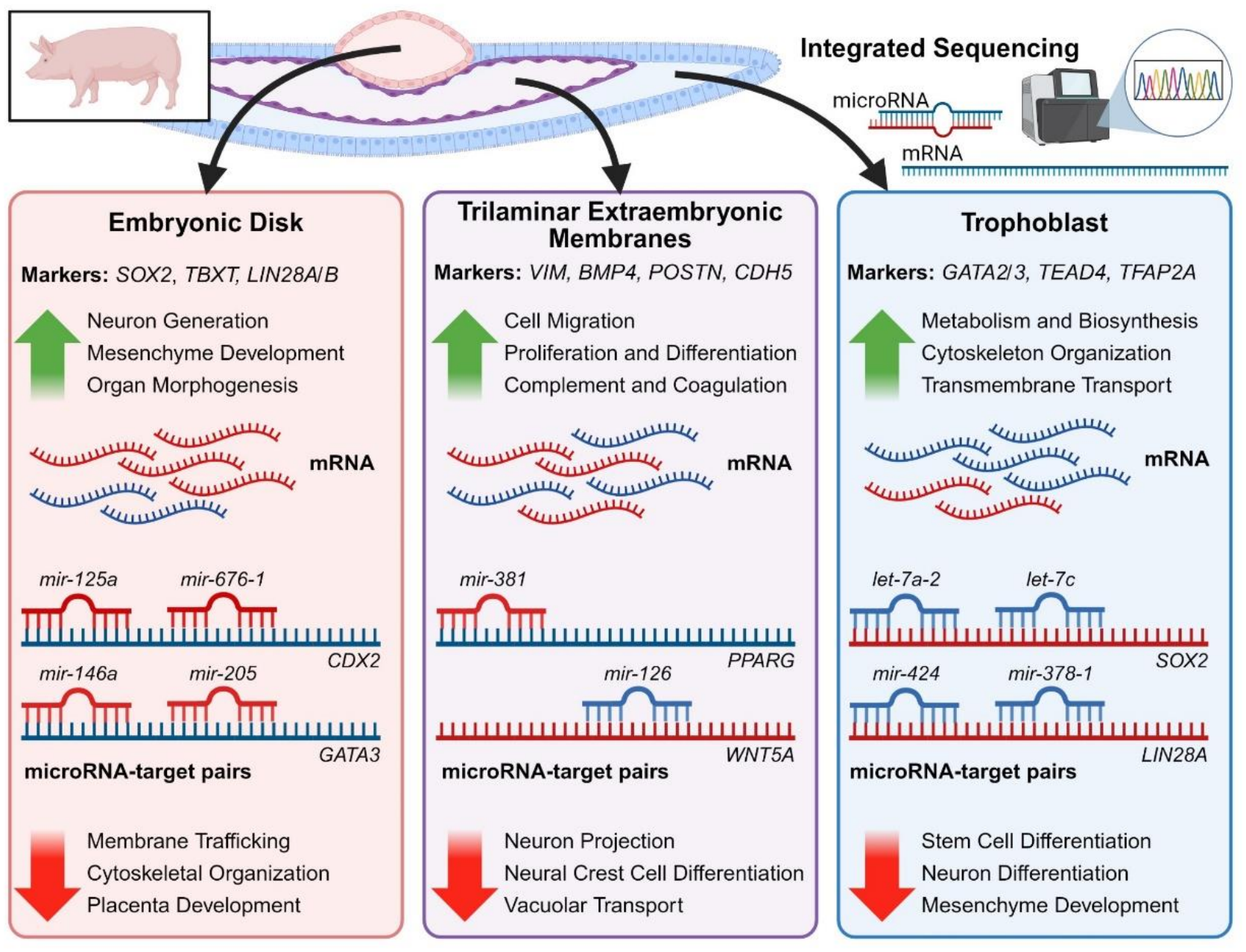

## Introduction

Early pregnancy is a dynamic period of sequential developmental changes. In humans and other domestic mammals, most pregnancy loss occurs during these first few weeks of gestation. Early pregnancy can be subdivided into pre- and peri-implantation periods. For farm species, the molecular mechanisms governing peri-implantation period are largely unknown as no suitable models exist to study cellular and physiological changes occur during the stage. Between 20% and 30% of all pregnancy losses occur during this underexplored period (Lambert et al., 1991; Reese et al., 2020; Wilcox et al., 1988). There are broad similarities in preimplantation development among mammals, but there is a substantial divergence in peri-implantation and placentation strategies (Gerri et al., 2020). Humans, mice, and rats are among species that have a true “implantation” which the trophectoderm cells of the blastocyst invade into the endometrial stroma. Alternatively, many ungulates initiate placentation by attaching to the endometrial surface with limited invasion of trophectoderm cells (Bazer and Johnson, 2024). There are also species-specific mechanisms driving conceptus elongation, fetal-maternal interactions, and maternal recognition of pregnancy. For example, between days 10 and 12 of pregnancy in swine, a rapid remodeling of the conceptus allows its transformation from spherical to tubular then a filamentous shape in hours. Secretion of the porcine-specific IL1B2 from the conceptus drives the migration of trophectoderm and endodermal cells to elongate the conceptus (Whyte et al., 2018).

Embryonic and extraembryonic development advance in tandem during peri-implantation. The germ layers form as the pig conceptus begins to elongate. By day 14 of pregnancy, the inner cell mass has transformed into an embryonic disc undergoing gastrulation. A rapid specification of cell populations drive neurulation and organogenesis. The diversification and expansion of these cell populations occur over several hours. The progenitor cells are transcriptionally distinct. For example, *FOXA2* and *TBXT* play a critical role in what cells directly form primitive endoderm or notochord progenitors (Simpson et al., 2024). Over the same period, the extraembryonic membranes are beginning to adhere to the luminal epithelium, utilizing interdigitating microvilli to mediate nutrient exchange at the fetal-maternal interface (Dantzer, 1985). Extraembryonic mesoderm migrates between the extraembryonic endoderm and trophectoderm. These tissues begin mediating nutrient exchange and transport at the fetal-maternal interface by day 16 of pregnancy. Persistent expression of genes such as GATA2, GATA3, and KRT7 supports differentiation of the peripheral trophoblastic cell populations of the placenta throughout the remainder of pregnancy (McCutcheon et al., 2025). In contrast, the interior layers are replaced by the expanding allantois, which will form the chorioallantoic placenta (Geisert et al., 2015; Johnson et al., 2021; Perry, 1981). A substantial gap in knowledge exists regarding the mechanisms regulating the development of these tissues during peri-implantation.

Previous reports have revealed that microRNAs (miRNAs) are critical regulators of early pregnancy in swine and other mammals. MicroRNAs are small noncoding RNAs, approximately 22 nucleotides in length, that function by repressing mRNA translation through various mechanisms. Like most genes, they are initially transcribed by RNA polymerase II but are cleaved to form a stem-loop intermediate, called a pre-miRNA. Once exported out of the nucleus, they undergo further processing by the Dicer endonuclease (DICER1) then loaded into Argonaute protein (AGO2) within the RNA-Induced Silencing Complex (RISC) for mRNA targeting (Bartel, 2004). There are dynamic changes in miRNA expression in the porcine conceptus and endometrium during early pregnancy (Krawczynski et al., 2015a; Krawczynski et al., 2015b; Yang et al., 2012). There is an increase in several genes critical for miRNA synthesis in the porcine conceptus between days 10 and 20. Notably, the genes *DICER1* and *AGO2* peak in expression at day 12 in the conceptus (Krawczynski et al., 2015b). MicroRNAs have been implicated in supporting in cellular differentiation and cellular reprogramming. For example, *miR-26a-5p* supports the proliferation of porcine trophoblast *in vitro*, whereas *miR-125b-5p* was inhibitory of trophoblast cell migration (Szuszkiewicz et al., 2022b). Other works demonstrated *miR-302a* and *miR-200c* improved induction of porcine induced pluripotent stem cells (Ma et al., 2014) and *miR-183* and *miR-302b* prevent the differentiation of embryonic stem cells (Moradi et al., 2023). During peri-implantation, miRNA biogenesis is present throughout the glandular and luminal epithelium, and miRNAs appear fine-tune conceptus attachment, immunomodulation, angiogenesis, and cell proliferation (Hong et al., 2019; Krawczynski et al., 2015a; Su et al., 2014). Additionally, extracellular vesicles mediate the transfer of mRNA and miRNA between the endometrium and conceptus. It has been reported that the expression of pregnancy supporting genes *LIF* and *LIFR* is influenced by extracellular miRNA during peri-implantation (Krawczynski et al., 2015b). Importantly, dysregulation in miRNAs at the fetal-maternal interface, especially those in the endometrium, are associated with pregnancy losses in pigs (Wessels et al., 2013).

Given the importance of miRNA-mediated regulation at the fetal-maternal interface, understanding the miRNA targeting dynamics throughout the conceptus would provide a more complete picture on the function of conceptus-derived miRNAs. This study integrated microRNA and mRNA sequencing to understand how layer-specific expression influenced the function of each embryonic layer with the porcine conceptuses during peri-implantation. Generating conceptuses constitutively expressing green fluorescent protein (GFP) allowed for practical dissections to isolate each conceptus layer. Bulk RNA and small RNA sequencing were then performed and subsequently analyzed to characterize the regulation of lineage differentiation during peri-implantation stage. This is the first study to pair these sequencing technologies to predict how miRNA-mediated regulation influences porcine conceptus development between its different layers.

## Materials and Methods

All procedures used in this study were approved by the University of Missouri-Columbia Institutional Animal Care and Use Committee under Protocol 44299.

### Animals, Conceptus Collections, and Dissections

After the detection of estrus, multiparous sows were artificially inseminated to a boar that constitutively expressed GFP (RRID:NSRRC_0016). Bred sows were euthanized via jugular injection of Euthasol (Virbac, Inc.) at either 14 or 16 days after artificial insemination (AI). The reproductive tracts were excised, placed on ice, and brought to the lab. The conceptuses were individually collected using the “floating” technique. Briefly, the tracts were rinsed with PBS then trimmed to remove mesometrium and other connective tissues. After 2 additional rinsings, the uterine horns were opened by cutting through the anti-mesometrial region, from the infundibulum to the uterine body. The opened tracts were submerged into a shallow bath of PBS. Stretching of the endometrial folds allowed each conceptus to detach and “float” to the surface for collection. Using a transfer pipette, a conceptus was moved between petri dishes with PBS and gently washed three times. Using a stereo microscope fluorescence adapter (Electron Microscopy Sciences, Inc., SFA-RB), conceptuses were illuminated by a Royal Blue light source (440-460 nm), and the location of each embryonic layer was identified due to GFP emission. Transverse dissections were made to separate the conceptus layers: embryonic disc (ED), trilaminar extraembryonic membranes (TEM), and trophoblast (TB). An additional dissection of TEM/TB was used for conceptus sexing. The conceptus layers were collected, flash frozen, and stored at -80℃ until RNA/DNA extraction. Images of the conceptuses were acquired using a Leica M205 FCA fluorescent stereoscope and Leica DFC 7000 T camera.

### Conceptus sexing by genomic PCR

Conceptuses were sexed through genomic amplification of sex-linked gene, *DDX3X/Y*, as previously described (Lucas et al., 2020). Conceptus tissue was incubated in 300 μL lysis buffer (40 mM Tris, pH 8.9; 0.9% Triton X-100; 0.9% Nonidet P-40; 0.4 mg/mL proteinase K) at 65℃ for 30 min and then heated to 95℃ for 10 min. The conceptus lysate (2 μL) was used as the PCR template.

Amplification was performed with DreamTaq DNA Polymerases (ThermoFisher, Inc., EP0702) under the following PCR conditions: initial denaturation at 95℃ for 2 min, 35 cycles of denaturation at 95℃ for 15 s, annealing at 64℃ for 30 s, and extension at 72℃ for 30 s, and a final extension at 72℃ for 5 min. The primers used for amplification of *DDX3X/Y* are forward 5’-TGCTTGCTCGTGATTTCTTGGA-3’ and reverse 5’-GCCACTAGAATTGGGCTTTTTCCT-3’. PCR products were separated by electrophoresis on a 2% agarose gel and imaged. Primers amplify near identical regions on porcine X and Y chromosomes yielding PCR-fragments of 485 bp (*DDX3X*) and 545 bp (*DDX3Y*), respectively. Positive controls were derived from ear tissue collected from newborn male and female piglets. Genomic DNA of the controls was extracted using PureLink Genomic DNA Mini Kit (ThermoFisher, Inc., K182002) according to manufacturer’s instructions; 0.5 ng was utilized for PCR.

### Total RNA extraction

Each tissue was resuspended in 1 mL of TRIzol Reagent (ThermoFisher, Inc., 15596026) and homogenized using gentleMACS M Tubes (Miltenyl Biotec, Inc., 130-093-236) and gentleMACS Octo Dissociator system. The homogenate was transferred to a 2 mL tube; 200 μL of 1-bromo-3-chloropropane was added, followed by vortexing and incubation at room temperature for 5 min. The samples were centrifuged at 12,000 g for 15 min at 4℃. Afterwards, the aqueous phase was transferred to sterile 1.5 mL tube, to which 500 μL of isopropanol was added to precipitate RNA. After a 10 min incubation, samples were centrifuged at 12,000 g for 10 min at 4℃. The subsequent RNA pellet was washed with 75% ethanol and centrifuged at 7,500 g for 5 min at 4℃; these washes were repeated three times. The RNA pellets were air-dried for 10 minutes, resuspended in 100 μL of nuclease free water, and incubated at 60℃ for 10 min to solubilize. The RNA concentration was determined using the Nanodrop One system. Sample RNA was stored at -80℃ until it was submitted for sequencing.

### Library Preparation, Illumina Sequencing, and Mapping to Genome

The sample RNA was submitted to the University of Missouri Genomics Core for bulk RNA and small RNA library preparation and sequencing. The integrity score of the purified RNA was determined to be >8 with the Agilent Bioanalyzer 2100 system. The libraries were constructed using the Illumina Stranded mRNA prep kit (Illumina, Inc., 20091655) and NEBNext Small RNA Library Prep Set (New England Biolabs, Inc., E7330) according to the manufacturer’s instructions. To summarize, from total RNA, mRNA was purified using oligo(dT) magnetic beads. The mRNA was fragmented then underwent first-strand and second-strand cDNA synthesis. The 3’ ends of the double-stranded fragments were adenylated and index adapters were ligated to the fragments. The adapter-ligated fragments were purified using AMPure XP magnetic beads, then amplified by PCR for 10 cycles, and purified again to generate the dual-indexed library. Alternatively, small-noncoding RNA isolation was initiated by ligating a small-RNA-specific adapter to the 3’-OH end of the miRNAs. The reverse transcription primer was hybridized to 3’ adapter followed by the ligation of the 5’ small-RNA-adapter to the transcript. The adapter-ligated transcripts were reverse transcribed and immediately amplified by PCR with index-containing primers for 12 cycles. The PCR product was purified using AMPure XP magnetic beads. The NovaSeq X Plus platform was used for sequencing. The mRNA library was sequenced at a depth of 50 million paired reads per sample with a read length of 100 bp. The small-RNA library was sequenced at a depth of 20 million single-end reads per sample with a read length of 75 bp. Raw data was demultiplexed with bcl-convert (version 3.6.3) then cleaned and trimmed by quality using Fastp (version 0.23.2) (Chen et al., 2018). Adapter sequences were removed, and bases with an average PHRED quality <20 were removed. Quality check metrics were compiled with MultiQC (version 1.13) (Ewels et al., 2016) and are summarized in Supplementary Table S1A. The cleaned reads were mapped Sscrofa11.1 genome assembly using STAR (version 2.7.11) (Dobin et al., 2013). For each library, quantification results were merged to create a count matrix whose values represented raw read counts. The Ensembl BioMart database was accessed, using biomaRt (Durinck et al., 2009), to retrieve Entrez Gene ID, gene symbols, and gene biotype.

### Differential Gene Expression and Functional Annotation

Software utilized to complete the downstream analysis is summarized in Supplementary Figure S1. Raw read counts were filtered to remove lowly expressed transcripts that averaged less than 1 count per million in at least 6-8 samples (corresponding to smallest treatment group size). Differential expression analysis was performed with DESeq2 (Love et al., 2014). Significance for pairwise comparisons was determined using the Wald test with Benjamini-Hochberg procedure to control false discovery rate. Significant results were those with an adjusted p-value below 0.05 and |log2fc| greater than 1 and 0.5 for mRNA and miRNA, respectively. For multiple comparisons (>2 groups in a term), we determined significance using the likelihood ratio test. This test compares two models, a full model and reduced model, to determine if the ‘removed term’ from the reduced model is responsible for a significant amount of the variation. The full model included variables of mother, conceptus sex, and conceptus layer; conceptus layer was the ‘removed term’ in reduced model. Significant results were those with an adjusted p-value below 0.05. After analysis, fold change was shrunken using lfcShrink command and ‘ashr’ as type of shrinkage (Stephens, 2017). The raw read counts underwent variance stabilizing transformation (VST) prior to the downstream analysis, and normalized read counts are reported in Supplementary Table S1B-I. The clusterProfiler package was utilized for over representation analysis (ORA) and gene set enrichment analysis (GSEA) on the differentially expressed genes (Xu et al., 2024). The Gene Ontology (GO) and Kyoto Encyclopedia of Genes and Genomes (KEGG) databases were utilized for functional annotations. In all instances, q-value cutoff was 0.10 and significance was determined by an adjusted p-value <0.05 and a tendency by an adjusted p-value <0.10.

### miRNA-Target Prediction, Correlation Analysis, and Suppressed Pathway Annotation

The TargetScan database (release 8.0) was utilized for miRNA-target prediction (McGeary et al., 2019). All predicted miRNA-target pairs were obtained by downloading the ‘Summary_Counts.all_predictions.txt.zip’ file from the TargetScan website (https://www.targetscan.org/cgi-bin/targetscan/data_download.vert80.cgi, accessed on 21 August 2025). Since there is high conservation of miRNA-target pairs among mammals (Friedman et al., 2009); we utilized the *Bos taurus*, *Mus musculus*, *Macaca mulatta*, and *Homo sapiens* predictions for the downstream analysis. *Sus scrofa* orthologs for all predicted miRNA and targets were retrieved using biomaRt (Durinck et al., 2009). The mammalian predictions were filtered to remove miRNA and targets with one-to-many, many-to-many, or no orthologous genes to *Sus scrofa*. Additionally, miRNA orthologs not yet included into the Ensembl BioMart database were manually identified using the RNAcentral database (https://rnacentral.org/, accessed on 29 August 2025). Correlation analysis was performed using the ‘stats’ package from R (version 4.5.0). Bivariate correlations between the conceptus layers was primarily assessed with Spearman’s rank correlation coefficient (ρ). Gaussian linear regression (GLM) was additionally performed to model mRNA expression as function of microRNA expression. P-values were adjusted for multiple testing using the Benjamini-Hochberg procedure. Significant correlations were defined as those with a negative slope, GLM adjusted p-value <0.10, and Spearman’s adjusted p-value <0.05. Since miRNA-mediated repression is not strictly a linear relationship (Denzler et al., 2016; McGeary et al., 2019), a more permissive threshold of 0.10 was adopted for the GLM analysis to retain potentially relevant miRNA-target pairs. After correlation analysis, the miRNA-target pairs were filtered to remove pairs with lowly abundant miRNA, averaging less than 6.6 VST-normalized counts. The ratio between average miRNA count and average target mRNA count was calculated for each conceptus layer. These ratios and log fold change values were utilized to filter the miRNA-target pairs to predict the suppressed target transcripts in each conceptus layer. The clusterProfiler package was utilized for over-representation analysis on the miRNA-targeted transcripts to identify suppressed biological processes and pathways within the conceptus layers. The GO and KEGG databases were utilized for functional annotations. For this analysis, the q-value cutoff was 0.10, significance was determined by an adjusted p-value <0.05, and a tendency by an adjusted p-value <0.10.

## Results

### Profiling mRNA and miRNA Expression in the Peri-Implantation Conceptus

Conceptuses expressing GFP were generated by breeding multiparous sows to a transgenic boar expressing GFP by artificial insemination. To capture the embryonic and extraembryonic development and function during peri-implantation, conceptuses were collected 14 and 16 days later. The intensity of the GFP signal allowed us to identify the embryonic and extraembryonic structures (Figure 1, Supplemental Figure S2). Notably, the location of the expanding extraembryonic mesoderm could be distinguished as it began lining the extraembryonic endoderm and trophoblast. Transverse dissections were made to separate the conceptus layers: embryonic disc (ED), trilaminar extraembryonic membranes (TEM), and trophoblast (TB). An additional dissection of TEM or TB was utilized to sex the conceptuses prior to sequencing (Supplemental Figure S3). Illumina-based sequencing was performed on each dissected tissue layer. All samples passed the RNA quality control prior to mRNA sequencing. An average 36,619,724 reads passed quality filtering per sample and 95% of transcripts were mapped to the porcine reference genome, Sscrofa11.1. Five samples had poor quality prior to miRNA sequencing. For the remaining miRNA samples, an average 8,084,443 reads passed quality filtering per sample with 62% being uniquely mapped and 30% being mapped to multiple locations in the reference genome (Supplemental Table S1A). These datasets were subsequently utilized to predict miRNA-mediated suppression of genes and biological processes in the embryonic layers (Figure 2A). Global mRNA and miRNA expression patterns were evaluated using VST-normalized expression values. Hierarchical clustering of the most abundant mRNA transcripts revealed broad similarities among conceptus layers between the two days (Figure 2B). In contrast, clustering of the most abundant miRNAs of identical layers differed between days 14 and 16, especially in the ED (Figure 2C). Principal component analysis of the complete dataset verified a separation in samples by conceptus layer and day of collection. Samples clustered more tightly by conceptus layer than by day of collection (Figure 2D-E). The sequencing identified 19 porcine specific miRNAs expressed within the peri-implantation conceptus. For the ED and TEM, respectively, 11 and 8 porcine-specific miRNAs were differentially expressed between days (Supplemental Figure S4). Sex of the conceptus had little to no influence on expression; 0 differentially expressed miRNAs and 31 differentially expressed genes, mostly from sex chromosomes, were found between the sexes (Supplemental Figure S5). Preliminary evaluation confirmed the ED-exclusive expression of several pluripotency genes and germ layer markers, including *SOX2*, *TBXT*, *IGFBP2*, *LIN28A/B*, and *EOMES* (Zhi et al., 2022; Simpson et al., 2024). Many trophectoderm markers were most abundant in the TB, such as *GATA2, GATA3*, *KRT7*, *TEAD4*, and *TFAP2A* (Park et al., 2026). Our sequencing confirmed the expression of several markers for extraembryonic mesoderm within the TEM. These markers included *VIM*, *BMP4*, *COL3A1*, and *POSTN* (Simpson et al., 2024; Wang et al., 2025). Furthermore, several markers of vasculature development and endothelial progenitors were also expressed: *FOXF1*, *CDH5*, *ERG*, and *KDR* (Ren et al., 2019) (Supplemental Table S1B-E). These findings demonstrate that the conceptus layers can be separated and sequenced through physical dissection.

**Figure 1.**
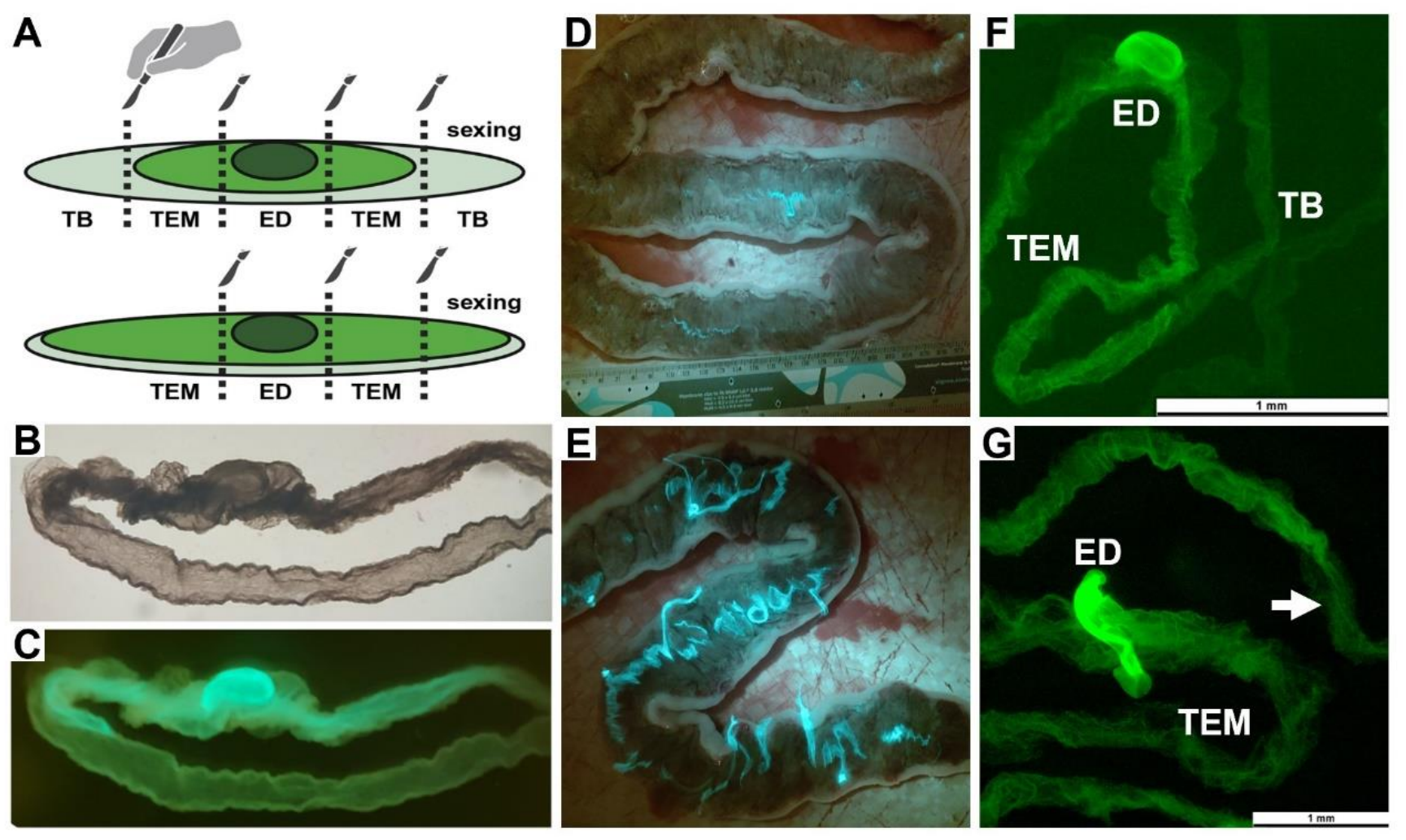
Collection and dissection of GFP-expressing porcine conceptuses. **(A)** Diagram of the transverse dissection site on porcine conceptuses; 14 days post-AI on top and 16 days post-AI on bottom. **(B)** Representative image of day 14 conceptus under brightfield and **(C)** fluorescence filter prior to conceptus dissection. **(D)** Uterus was opened along the anti-mesometrial region and submerged in a shallow bath of PBS. Fluorescent signal reveal’s location of the conceptuses within the uterus 14 days post-AI and **(E)** 16 days post-AI. **(F)** Image of day 14 conceptus reveals the expanding extraembryonic mesoderm within the TEM region. **(G)** By day 16, the mesoderm has expanded to the ends of the trophectoderm; approximately 50 cm from the embryonic disc. The arrow depicts the distal region of the trophoblast. *Alt text: Diagrams detailing dissection locations and images of porcine conceptuses at days 14 and 16 of pregnancy*.

**Figure 2.**
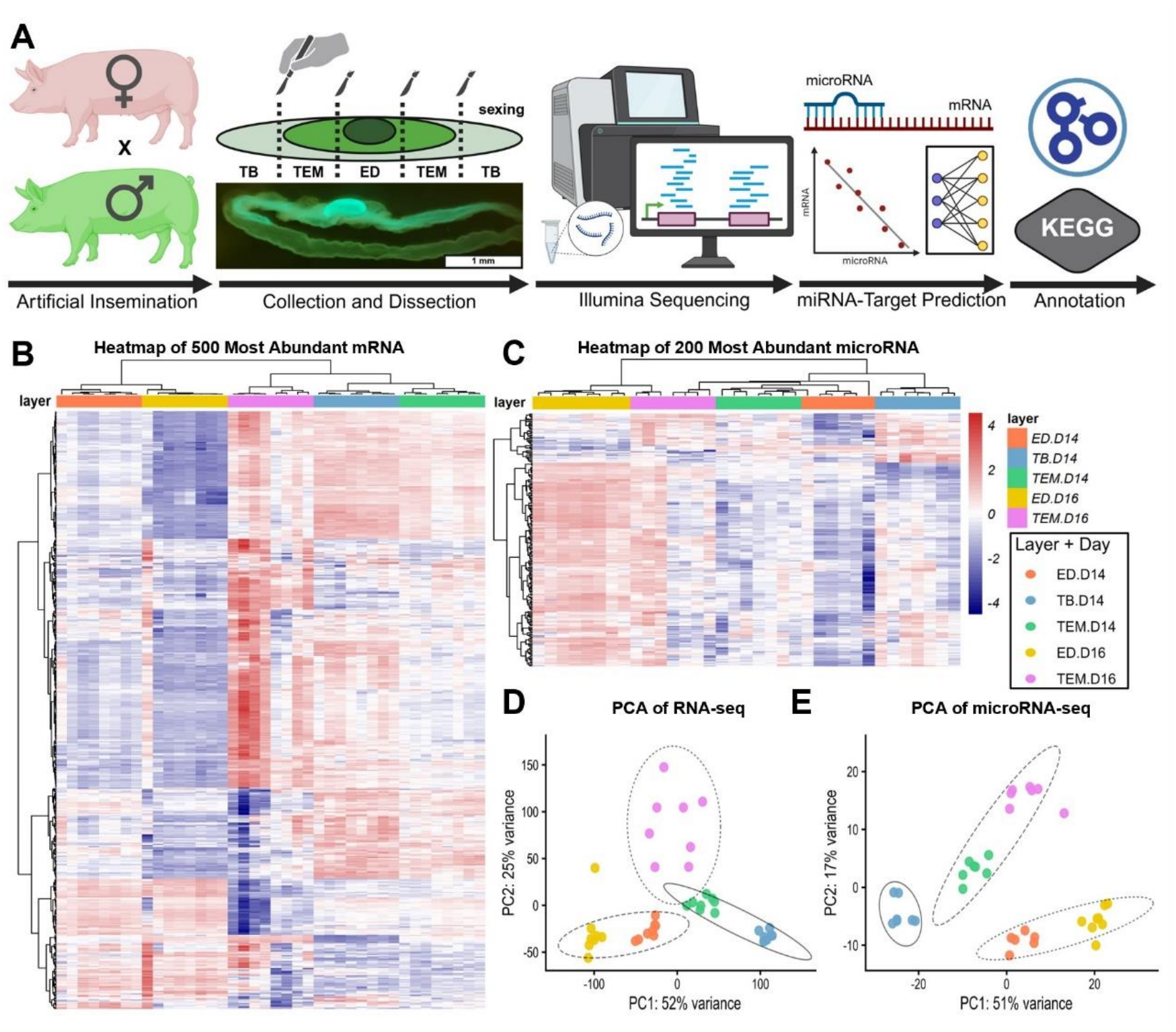
Profiling mRNA and microRNA expression in the peri-implantation conceptus. **(A)** Diagram demonstrating experimental methodology. Dissected layers of the peri-implantation conceptus underwent bulk RNA and small-RNA sequencing, followed by prediction of miRNA-target pairs and subsequent annotation of biological pathways. The Gene Ontology logo is reproduced from the Gene Ontology Consortium (CC BY 4.0). **(B)** Heatmaps of the most abundant mRNAs and **(C)** microRNAs in each conceptus layer revealing broad similarities in expression. **(D)** Principal component analysis and K-means clustering (k=3) of mRNAs and **(E)** microRNAs revealing clear separation in samples by conceptus layer and day of collection. *Alt text: Diagram of experiment methodology and figures demonstrating global patterns of sequencing results*.

### Biological Processes and Pathways Driven by Overexpressed Transcripts

Functional annotation of the D14 porcine conceptus revealed distinct functional profiles between the ED and TB with TEM occupying an intermediate position. Across D14 ED, there is an increase in various morphological and developmental processes, such as mesenchyme development, generation of neurons, and circulatory system development. This is supported by several pathways involved in synapse assembly, WNT and MAPK signaling, and circadian entrainment. On the other hand, TB-upregulated processes, relative to the ED, were enriched in transport, cytoskeletal, and homeostatic function. These processes and pathways support the specialization of the TB as a barrier and nutrient exchange occurring at the fetal-maternal interface. The ED-versus TEM comparisons captured the same morphological pathways with moderated enrichment, but the TEM was elevated in cell proliferation, locomotion, and Notch signaling. When compared to TB, the TEM retained several ED-like enrichments, such as mesenchyme development and stem-cell differentiation, but was enriched in TB-specific terms, like migration and epithelium development. Additionally, within this comparison, there was an enrichment of terms involved in extracellular matrix organization, focal adhesion through integrins, and growth-factor signaling (Figure 3A-B, Supplemental Table S2A-D). Collectively, a clear functional divergence exists between the ED and TB on day 14, but the TEM blends aspects of these layers together by enriching pathways upregulated in these other layers. The embryonic layers continued to diverge into day 16. The D16 ED is centered on neuron differentiation, regionalization, mesenchyme development, and organ morphogenesis. In contrast, D16 TEM was enriched in pathways associated with aerobic respiration, lipid and carboxylic-acid metabolism, and cellular catabolism. (Figure 3C-D, Supplemental Table S2E-F). Collectively, the D16 ED appears to be adapting towards developmental patterning and transcriptional regulation, whereas the D16 TEM is optimized for energy production, nutrient transport, and metabolic support of the conceptus. Comparison of the conceptus tissues between days demonstrated a clear functional shift in biological processes and function. In the D14 TEM, there is an enrichment in cell-cycle progression, chromosome organization, DNA metabolic processes, and p53 signaling. The D16 TEM has enriched processes involved in coagulation, complement cascade, antigen presentation, and platelet activation. There is additional support extracellular matrix remodeling, cell adhesion and integrin binding (Supplemental Table S2G-H). These processes indicate the rapid proliferation of the TEM, which can be distinguished by the increase in size of the yolk sac and TEM between D14 and D16 (Figure 1C-G). Few processes were enriched in the D14 ED versus the D16 ED that involve transmembrane transport and energy production. Furthermore, the D16 ED was enriched in pathways that regulate cardiovascular, cytoskeletal, and muscle development. Additionally, there is an enrichment in DNA-binding transcription factor activity, morphogenesis, and pattern specification in the D16 ED (Supplemental Table S2I-J). This difference in D14-to-D16 transcription profile reflects the progression of metabolic preparedness to extensive development and differentiation of the ED (Figure 1F-G).

**Figure 3.**
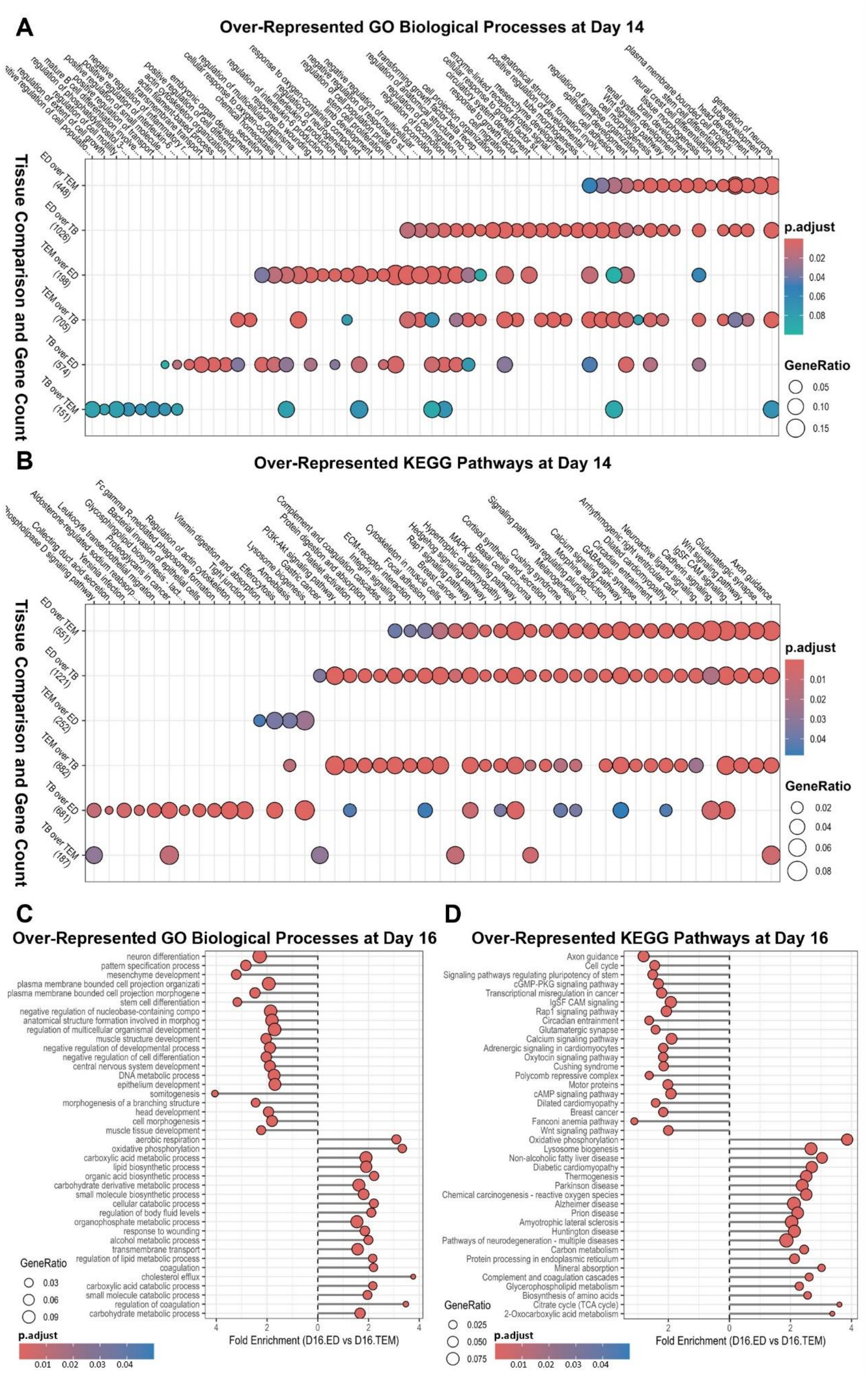
Functional Annotation of overexpressed mRNA transcripts in peri-implantation conceptus. **(A)** Over-represented Gene Ontology and **(B)** KEGG terms between the layers of the D14 conceptus: ED, TEM, and TB. **(C)** Over-represented Gene Ontology and **(D)** KEGG terms between the layers of the D16 conceptus. In all instances, significance was determined by an adjusted p-value <0.05 and a tendency by an adjusted p-value <0.10. *Alt text: Dot plots detailing the different processes and pathways driven the most abundant genes*.

### Prediction of microRNA-Targeted Transcripts within the Peri-Implantation Conceptus

MicroRNAs are one of the most abundant regulatory molecules with a well-established mechanism of post-transcriptional regulation (Supplemental Figure S6). Yet, a dedicated porcine miRNA-target database is not currently available. To address this limitation, the TargetScan database, which is a database of conserved mammalian miRNA-target pairs, was utilized for miRNA-target prediction. Predictions from TargetScan are based on the complementary sequences between the microRNA’s seed region. The seed region is the site of target recognition for miRNAs as this sequence is complementary to the 3’ untranslated region of target transcripts (McGeary et al., 2019). For this database, target sites are classified by the number of matching bases between the miRNA and target site (Figure 4A). Previous authors have found a high conservation of target sites and target transcripts for broadly conserved microRNAs across mammals (Friedman et al., 2009). Thus, predictions from various mammalian species were mapped to their porcine orthologs through Ensembl BioMart database, and some orthologs were manually identified using the RNAcentral database (Supplemental Table S3A). These conserved miRNA-target pairs were integrated with our sequencing data with the objective of predicting miRNA-mediated regulation in the peri-implantation conceptus.

**Figure 4.**
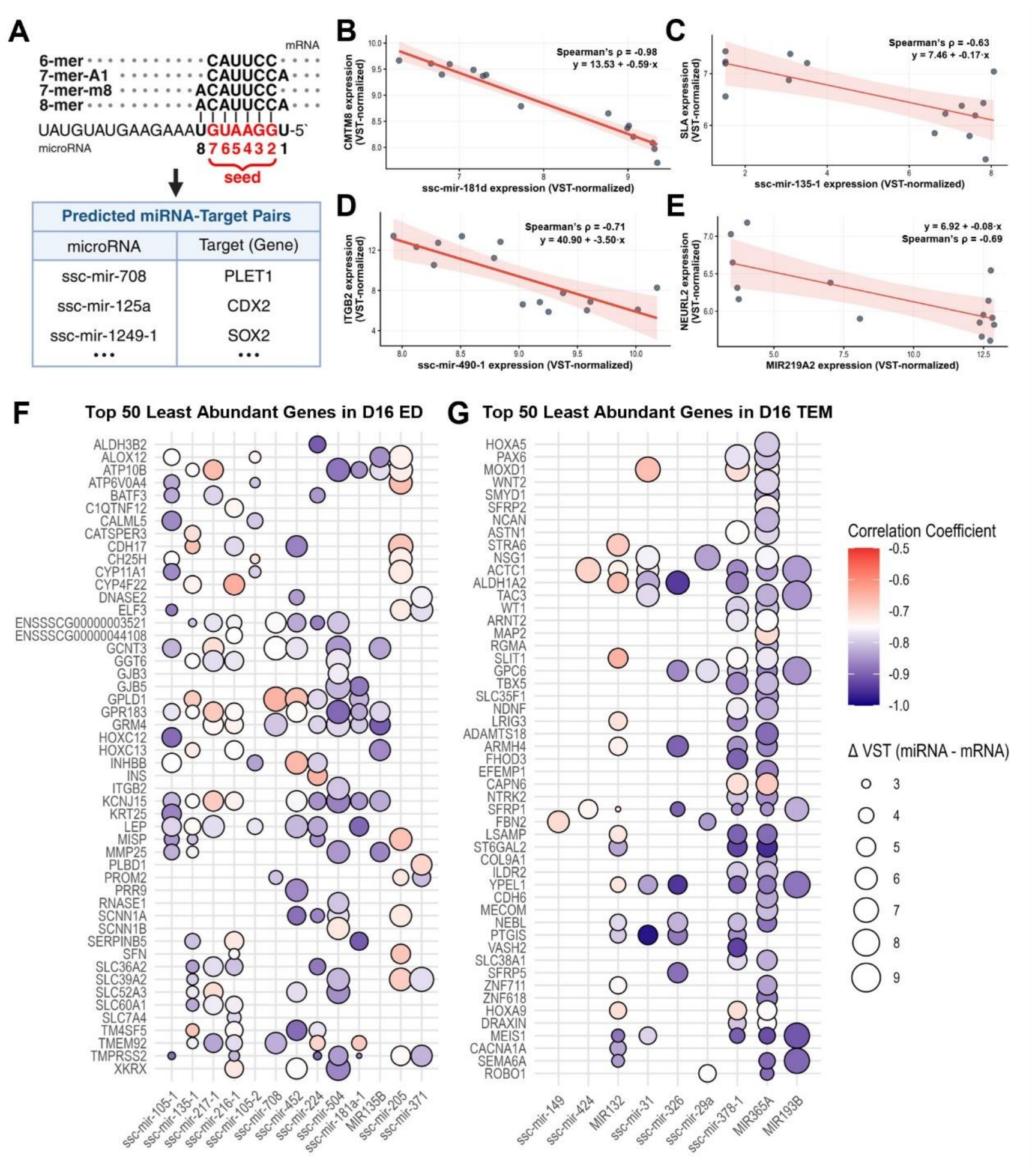
Prediction of microRNA-targeted transcripts within the peri-implantation conceptus. **(A)** Diagram of TargetScan database prediction of miRNA-target pairs. Target sites within the 3’UTR of target transcripts are classified by the quality of seed pairing; 8mer is the highest, followed by 7mer-m8, 7mer-A1, and 6-mer sites. **(B-E)** Representative scatterplots demonstrating the inverse relationship between miRNAs and their targets. We utilized Spearman’s rank correlation coefficient and Gaussian linear regression to model the magnitude and direction of the miRNA-target relationship. **(F)** Representative dot plots of the most targeted transcripts in the D16 ED and **(G)** D16 TEM. Spearman correlation coefficient is denoted by dot color. Dot size was a measure in the difference of the average miRNA transcript abundance (VST-normalized) subtracted by the target transcript abundance (VST-normalized). *Alt text: Diagram summarizing microRNA target site identification and graphs summarizing the variation in microRNA-target relationships and least abundant genes in the conceptus layers*.

Each predicted miRNA-target pair was evaluated for an inverse relationship between microRNA and mRNA expressions within each conceptus layer. Spearman’s rank correlation coefficient and Gaussian linear regression were used to model the magnitude and direction of the miRNA-target relationship. Representative scatterplots from D16 ED illustrate the variation among miRNA-target pairs. Among the significant pairs, Spearman’s coefficient ranged from -0.98 to -0.63 with an average value of -0.78 and (Figure 4B-C). The regression slope (β) of significant pairs averaged -0.51 but ranged from -0.08 to -3.50 (Figure 4D-E). Representative dot plots of the least abundant transcripts in the day 16 conceptus demonstrate that individual microRNAs target multiple mRNAs within each layer. Notably, the top target pairs in D16 ED overlap with several microRNAs with variable correlation coefficients, but the top pairs of D16 TEM are overwhelming targeted by two miRNAs, *ssc-mir-378-1* and *MIR365A*, with high correlation coefficients (Figure 4F-G). Similar patterns are observed for the day 14 comparisons (Supplemental Figure S7). Next, the global patterns of miRNA-mRNA regulation were evaluated across the conceptus layers. Based upon all predicted miRNA-target pairs from TargetScan, correlation histograms demonstrate a high density of significant negative correlations between the D14-ED-TB comparison and the D16-ED-TEM comparison (Figure 5A-D). Venn diagrams illustrate the overlap of miRNAs and their predicted targets between our comparison groups. On D14, 95% of all differentially expressed miRNAs and predicted targets were identified in the ED-TB comparison (Figure 5E). There is a substantial overlap in the regulatory landscapes of D14-ED-TB comparison and D16-ED-TEM comparison. However, 63% of miRNAs and 56% of predicted targets were unique to individual embryonic layers between D14 and D16 (Figure 5E-H). Lastly, we assessed the quality of the predicted miRNA-target pairs across each conceptus layer. Target pairs were grouped according to the degree of matching between the miRNA seed region and the target transcript. Across all four groups, 7mer-m8 was the most common pairing type, followed by 7mer-A1 and 8mer. This differs from previous observations that the 8mer pairing was the most common across the genome (Friedman et al., 2009). The total number of predicted miRNA-target pairs varied considerably between the four groups (Figure 5I–L). Altogether, these results indicate that most miRNA-mediated regulation within the conceptus isolated to the embryonic disc and external trophoblastic layers during peri-implantation.

**Figure 5.**
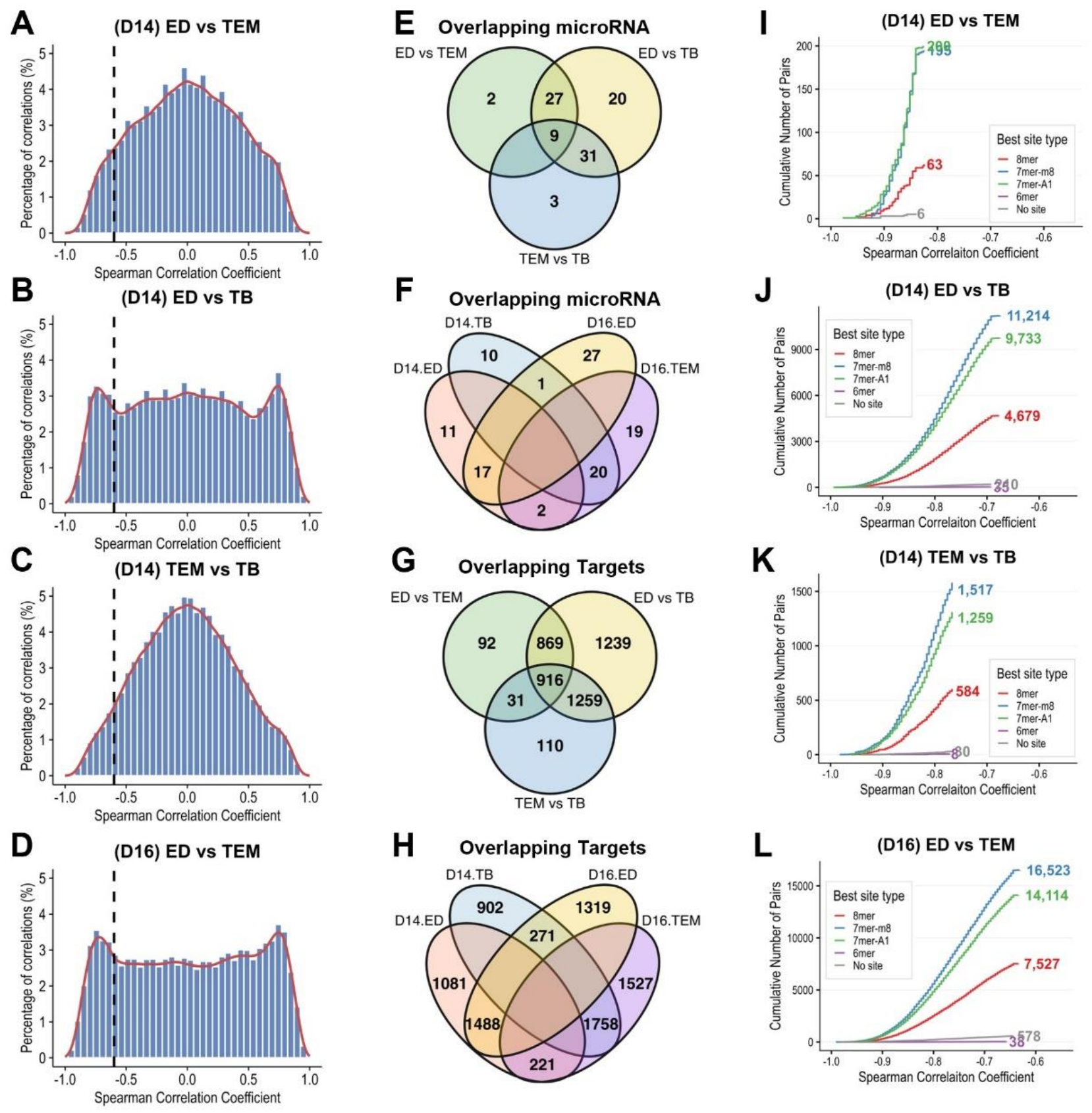
Global patterns in the miRNA-targeting landscape across the conceptus layers. **(A-D)** Histograms demonstrating the distribution of spearman correlation coefficient for the miRNA-target pairs between the examined conceptus layers. The dashed line denotes the boundary between the significant and nonsignificant miRNA-target pairs. **(E-H)** Venn diagrams demonstrating the overlap in miRNAs and target transcripts between the conceptus layers. **(I-L)** Cumulative target curves that identify the total number of miRNA-target pairs, within each conceptus layer, based upon the quality of seed pairing. *Alt text: Graphs highlighting the number of significant correlations (A to D), overlapping microRNA and targets (E to H), and total counts of microRNA-target pairs based on seed quality (I to L)*.

### Multi-microRNA Regulation of Suppressed Transcripts and Pathways

The regulatory dynamics of each miRNA across the conceptus layers were evaluated by examining the distribution of Spearman’s coefficients among its predicted target transcripts (Supplemental Table S3B-E). Representative distribution plots from the D16 conceptus ranked miRNAs according to total number of predicted targets. The D16 ED has multiple microRNAs with correlations which cluster above or below the average correlation coefficient of the significant miRNA-target pairs (ρ_mean_ = -0.78). For example, *ssc-mir-504*, *ssc-mir-205*, and *ssc-mir-371* each have over 700 predicted targets with most possessing below average correlation coefficients. Conversely, *ssc-mir-146a*, *ssc-mir-452*, and *ssc-mir-217-1* are well above average (Figure 6A). Many D16 TEM distributions cover a wider range of correlation coefficients. For example, ssc-mir-378-1, MIR193B, and MIR132 each have more than 680 predicted targets spread across correlation coefficients ranging from -0.90 to -0.65 (Figure 6B). Similar distribution dynamics were observed on day 14, but comparisons including TEM had a higher-than-average spearman correlation coefficient (Supplemental Figure S8). Since transcripts often contain binding sites to multiple miRNAs, how microRNAs converged onto single transcripts was evaluated. Representative bipartite plots examine how multiple miRNA target genes that are critical for lineage differentiation. Within D16 ED, there is substantial overlap in the targeting of genes that are known trophoblast markers (Figure 6C). For example, *CDX2* is targeted by 13 miRNAs, four of which have a correlation coefficient greater than -0.95 (*ssc-mir-125a*, *ssc-mir-676-1*, *ssc-mir-615*, and *ssc-mir-504*). Alternatively, there is substantial targeting of multiple pluripotency-related gene families in the D16 TEM (Figure 6D). For instance, *SOX2* and *SOX11* are targeted by four miRNAs which overlap (*ssc-mir-129b*, *ssc-mir-1249-1*, *ssc-let-7c*, and *ssc-let-7a-2*) and three which are independent (*MIR132*, *ssc-mir-339-2*, and *ssc-mir-326*). These results suggest that multi-miRNA targeting of transcripts confers flexible regulation of transcription within rapidly developing conceptus layers.

**Figure 6.**
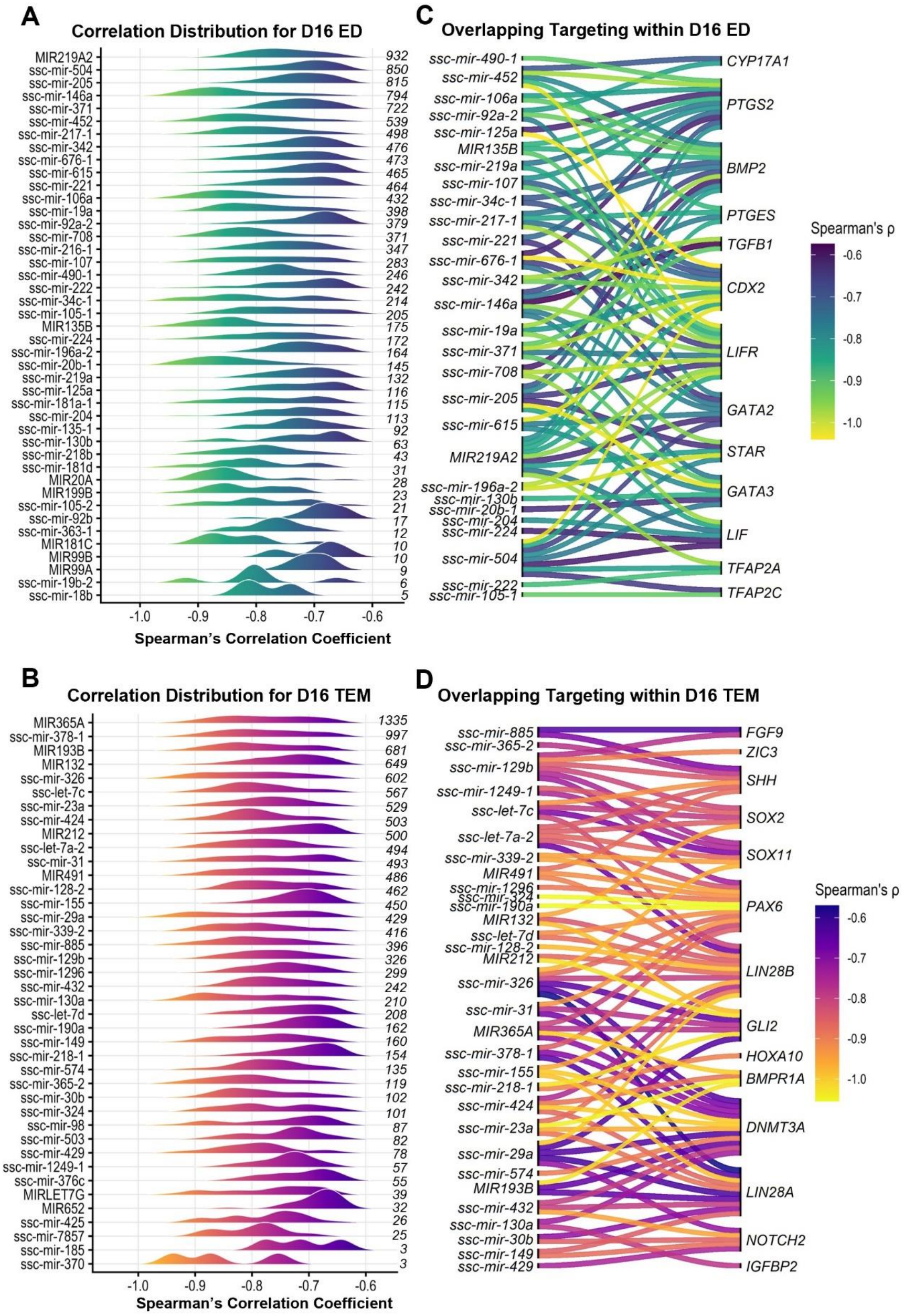
Regulatory dynamics of each miRNA in the D16 conceptus. **(A)** Distribution of spearman correlation coefficients for each miRNA within the D16 ED and **(B)** D16 TEM. MicroRNAs are ranked according to total number of predicted targets. **(C)** Representative bipartite plots demonstrate how multiple miRNAs target genes critical for lineage differentiation in the D16 ED and **(D)** D16 TEM. Spearman correlation coefficients are denoted by color within each plot. *Alt text: Figures highlighting the number of targets for each microRNA and select genes targeted by multiple microRNAs*.

Lastly, we analyzed miRNA-targeted transcripts to identify the biological processes regulated by miRNAs. Layer-specific functional signatures were identified in the D14 conceptus. Across D14 ED, there was a decrease of pathways associated with protein synthesis and ribosomal function, membrane trafficking, and cytoskeletal organization. Alternatively, various developmental processes were suppressed in D14 TB, including mesenchyme and stem cell differentiation, neuron generation, and embryonic patterning. Suppressed processes within the D14 TEM blends aspects of ED and TB together. There is an inhibition of neuron projection and differentiation and a tendency to suppress axon guidance when TEM is compared to ED. Our analysis does demonstrate a tendency to inhibit mesenchyme cell development and migration, but this is likely a consequence of the surrounding TB which these processes are being targeted. Processes involving vacuolar and endosomal transport were uniquely suppressed in the TEM, when compared to the TB (Figure 7A-B, Supplemental Table S4A-B). These patterns indicate that miRNA-mediated regulation of transcription functions as a layer-specific filter. A shift occurs in the D16 ED as metabolic processes are targeted: carboxylic acid, organic acid, lipid, ketone, and sterol metabolism. Additionally, there was an inhibition of cellular transport, lysosomal, protein processing, and endoplasmic reticulum stress pathways. The D16 TEM was similar to the D14 TB and D14 TEM as pathways involved in organ morphogenesis, neuron differentiation, and pattern specification. Additionally, there is targeting of processes involved with the cell cycle, proliferation, DNA integrity, and RNA processing and regulation. Interestingly, various signaling pathways were predicted to be under miRNA-mediated regulation. There is a mediation of Wnt, Hif-1, and mTOR signaling pathways across both layers, whereas VEGF and TNF signaling were targeted in the ED while Hedgehog and TGF-beta signaling were targeted in the TEM. (Figure 7C-D, Supplemental Table S4C-D). Lastly, the genes within each suppressed process and pathway were mapped to their respective miRNAs. For the ED and TB comparison on D14, each miRNA contributed to an average of 6.1 and 5.4 target transcripts to each suppressed GO term and KEGG pathway, respectively. Similarly, each miRNA contributed an average of 4.9 and 4.5 target transcripts for the processes and pathways between the D16 layers. The most robust processes/pathways were targeted by multiple miRNAs. For example, within the D14 TB, embryo development and neurogenesis each had over 90 genes targeted by 24 unique miRNAs. This increases as these processes are under the regulatory control of more than 35 miRNAs within the D16 TEM. Similar patterns can be found for processes such as protein transport and autophagy in ED (Supplemental Table S4E-H). We identified a small overlap in suppressed processes and pathways between D14 and D16. A total of 81 and 185 terms were shared between the ED and TEM-TB, respectively, between these days. On the other hand, over 500 and 800 terms are unique to the ED and TEM-TB, respectively, for each day; highlighting the dynamic regulatory capacity of miRNAs during peri-implantation.

**Figure 7.**
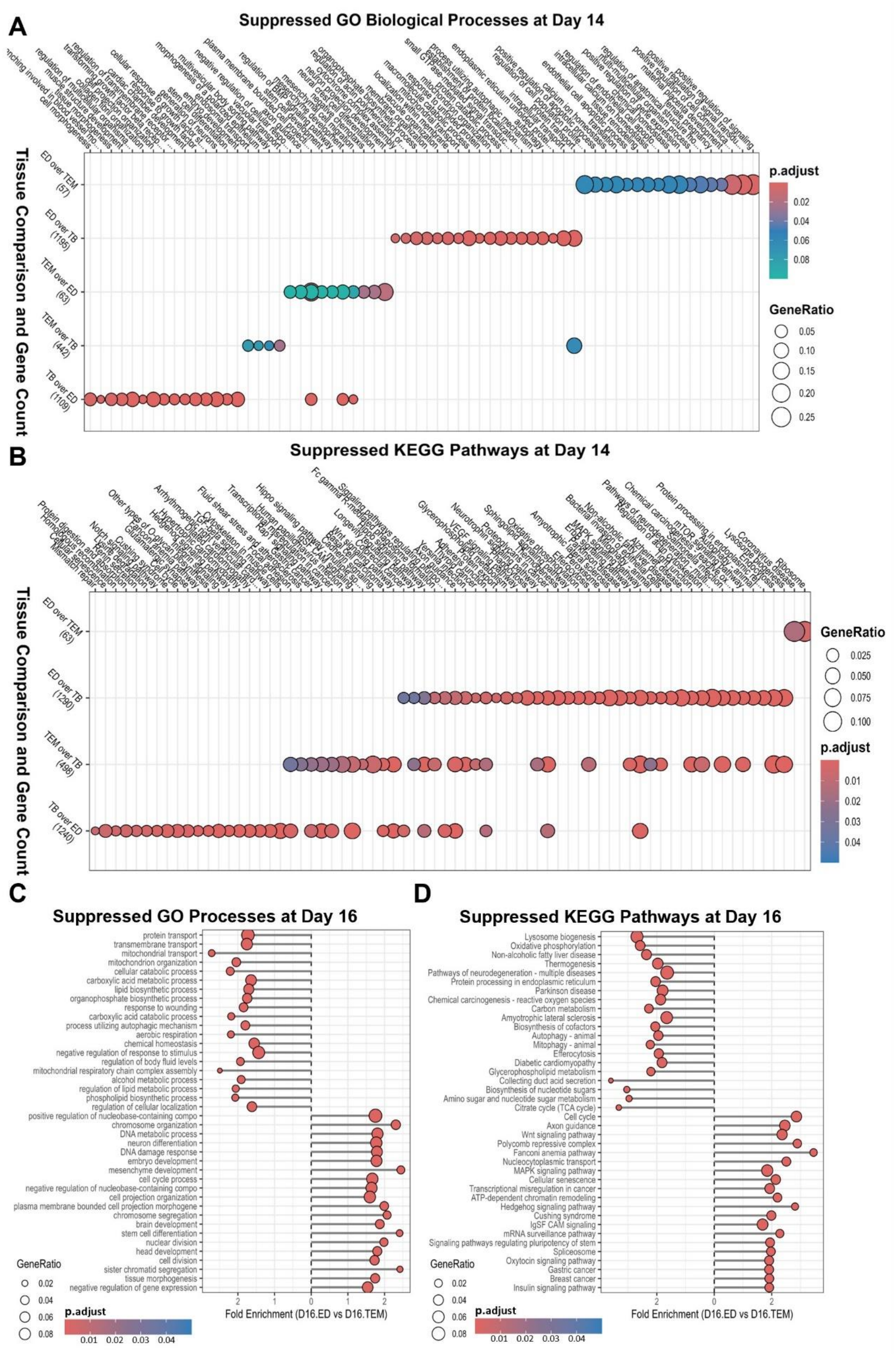
Functional Annotation of suppressed target transcripts in peri-implantation conceptus. **(A)** Over-represented Gene Ontology and **(B)** KEGG terms for the miRNA-targeted transcripts between the layers of the D14 conceptus: ED, TEM, and TB. **(C)** Over-represented Gene Ontology and **(D)** KEGG terms for the miRNA-targeted transcripts between the layers of the D16 conceptus. In all instances, significance was determined by an adjusted p-value <0.05 and a tendency by an adjusted p-value <0.10. *Alt text: Dot plots detailing the different processes and pathways driven the mRNAs which are targets of microRNAs in each layer*.

## Discussion

In the present study, fluorescence-guided dissection of GFP-expressing conceptuses enabled the separation of the embryonic disc and the layers of the extraembryonic membranes. The exclusive expression of established lineage markers confirmed this methodology could capture transcriptional dynamics at a tissue-level. For example, Vimentin (VIM) a marker of differentiated mesoderm (Sun et al., 2015), was exclusively expressed within the TEM. Furthermore, several markers of extraembryonic mesoderm (*BMP4*, *TMEM88*, *COL3A1*, and *POSTN*) were also present in this extraembryonic layer (Simpson et al., 2024). This approach provided an opportunity to characterize the migrating mesoderm within the TEM and evaluate how this layer begins to support the fetus. As we previously mentioned, terms involving extracellular structure and integrin signaling are enriched in the TEM when compared to the TB. These pathways have been extensively examined at the fetal-maternal interface, but mesodermal components have not been characterized in swine (Johnson et al., 2025). A previous report that examined bovine extraembryonic mesoderm found these cells expressed various integrins and were capable of migration, spreading across the surface of an *in vitro* culture plate (Hue et al., 2015). Likely, this is a conserved mechanism of mesodermal migration within these extraembryonic tissues in ungulates. It has also been shown that extraembryonic mesoderm exerts paracrine signaling effects on the trophectoderm. For example, the extraembryonic mesoderm produces BMP4 which exerts paracrine signaling effects by activating the SMAD1/5/8 signaling pathways in the neighboring trophectoderm during conceptus elongation around day 12 (Valdez Magaña et al., 2014). We found several signaling pathways enriched in the TEM that have been implicated in driving paracrine effects in other tissues. Principally, the PI3K-Akt signaling pathway was over-represented, including the members *FGF10* and *VEGFA*. It has been shown that FGF10 has a paracrine effect on trophectoderm cells in cattle and sheep by stimulating the migration cells and inducing their secretion of *IFNT* (Cooke et al., 2009; Yang et al., 2011). Similar effects are found in porcine trophectoderm cells when treated with recombinant VEGF (Jeong et al., 2014). Additionally, the Wnt, TGF-β, and Notch signaling pathways were overrepresented within the TEM. These pathways are considered fundamental regulators of trophoblast proliferation and invasion in mice (Liu et al., 2024). Possibly, the expanding extraembryonic mesoderm may actively promote trophectoderm development during peri-implantation in a paracrine manner, potentially reinforcing the interactions at the fetal-maternal interface to promote early pregnancy success (Guzeloglu-Kayisli et al., 2009; Mathew et al., 2022). Taken together, the present data establish that fluorescence-guided isolation of GFP-labeled conceptus tissues provides a robust means of resolving lineage-specific transcriptional dynamics. With the recent production of GFP-expressing cattle and sheep (Crispo et al., 2015; Yum et al., 2018), the simple methodology and species-agnostic nature of this workflow make it readily adaptable to other ungulates.

MicroRNAs are among the most conserved regulatory elements in animal genomes. They are generated through a common biosynthetic pathway and possess a shared targeting mechanism across species (Bartel, 2004). The seed sequence, consisting of nucleotides 2-7 in the 5’ region of the mature miRNA, is the primary site of canonical binding through base-pairing between the miRNA and its target transcript. Although non-canonical interactions between the miRNA and target transcript exist, these interactions rarely result in repression of the transcript (Agarwal et al., 2015; Hall et al., 2025). Across species, there is a clear preservation of miRNA seed sequences and their complementary sites within the 3’-UTR of target transcripts (Friedman et al., 2009; Meunier et al., 2013). Over evolutionary time, there appears to be a continuous acquisition of new miRNAs as species diversify, accompanied by minimal losses to functional miRNAs (Sempere et al., 2006; Tarver et al., 2013). Previously newly acquired miRNAs were suggested to play a critical role in organ and tissue diversification as species evolve (Roux et al., 2012; Tarver et al., 2013). For example, miRNAs have been implicated in various processes critical to placental development, including trophoblast differentiation and migration, vascular development, and cellular metabolism at the fetal-maternal interface (Hayder et al., 2018). The loss of placental miRNAs has resulted in impaired trophoblast proliferation and invasion, leading to fetal loss in some instances (Inoue et al., 2017; Paikari et al., 2017). For this study, we leveraged the evolutionary preservation of miRNA-target pairs to perform target prediction across the porcine conceptus layers. Predictions obtained from the TargetScan database are based upon seed-matching between the miRNA and its putative target. We found more than 98% of our predicted pairs had the highest ranking of seed-matches (8mer, 7mer-m8, and 7mer-A1), indicating a high likelihood these pairs regulate important biological processes during the peri-implantation period in swine. The embryonic disc and extraembryonic layers displayed largely non-overlapping sets of miRNA-target pairs. This layer-specific distribution greatly influenced the identified miRNA-target pairs and subsequent suppressed biological processes and pathways that were predicted. Notably, the ED appeared to be transitioning toward lineage specification and organ development, whereas the TEM and TB appeared to be undergoing rapid cellular remodeling to establish the fetal-maternal interface. Across these days, 88% of the suppressed Gene Ontology terms differed between the conceptus layers, only 45 terms were shared between ED and TEM and TB at both D14 and D16. The prevalence of multi-miRNA targeting across the conceptus layers, especially on key lineage-specific markers, suggest that peri-implantation competence is shielded by a redundant regulatory network. The predicted targeting of *CDX2* by 13 miRNAs in D16 ED illustrates this principle as this gene is a critical regulator of trophoblast lineage identity (Liu et al., 2018). Collectively, our findings suggest that miRNA-mediated regulation is a dynamic mechanism which reinforces lineage divergence at a post-transcriptional level.

Reports in other domestic species have demonstrated that miRNA-mediated regulation is indispensable for early mammalian development. In the mouse, global disruption of miRNA biogenesis through a knockout of *Dicer1* results in abnormal embryo development with subsequent lethality by day 11.5 (Bernstein et al., 2003). The knockdown of *DGCR8*, another essential component of miRNA biogenesis, results in arrested development prior to blastocyst formation in cattle (Paulson et al., 2022). Interestingly, disruption in miRNA expression during peri-implantation has been implicated in increasing sub-fertility in cattle (Kasimanickam and Kasimanickam, 2023). Several miRNAs identified in the present study are compelling candidates for future investigation into the influence of miRNAs on conceptus viability and peri-implantation losses. Within the embryonic disc, *ssc-mir-452*, *ssc-mir-106a*, and *MIR135B* were among the miRNAs associated with broad regulation across developmental stages and converged on *BMP2*, *BMP7*, and *PTGS2*. These genes are particularly relevant to reproductive biology because BMP signaling contributes to cellular differentiation and tissue development, while PTGS2 is a central regulator of prostaglandin production and conceptus-maternal communication during the peri-implantation period (Sullivan et al., 2024; Yang et al., 2025). Conversely, *MIR365A*, *ssc-mir-378-1*, and *ssc-mir-424* exhibited substantial regulatory influence within the extraembryonic membranes and collectively converged on 48 predicted target genes, including *WNT5A*, *SMAD4*, and *TBX20*. These genes participate in signaling networks required for tissue patterning, cellular differentiation, and cardiovascular and neural development (Najas et al., 2020; Subashini et al., 2017; Takeuchi et al., 2005). Previous authors have highlighted the role of the let-7 family in early embryo development. Notably, this family is critical for determining cell-fate during blastocyst development (Liu et al., 2022) and is critical for conceptus elongation and implantation (Liu et al., 2012; Murphy et al., 2026). We found the let-7 family was overwhelmingly expressed in the extraembryonic layers. Five members contributed to the suppression of processes and pathways in D16 TEM. The member, *ssc-let-7c*, had the broadest targeting profile with 154 predicted target genes and 122 associated processes. There was a substantial overlap with *ssc-let-7a-2* which had 144 and 119 predicted targets and processes, respectively. The predicted targets (*BMP10*, *BMPR1A/B*, *WNT1*, *SOX9*, *TBX18*, *SHOX2*, and *SFRP2*) were significant contributors to various signaling pathways driving mesenchymal and endothelial development. We found *ssc-let-7d* had a higher focused biological signature; associated with 57 predicted target genes. Notable targets included *HEY2*, *MEF2C*, *VASH1/2*, *ACVR2B*, and *LIN28B* that are implicated to control proliferation and cell cycle. Unlike the previous members, *MIRLETG* and *MIRLET7I* had few predicted targets in the D16 TEM but they did not overlap with the other members. These two may influence epigenetic control through the targeting of *HMGB2*, *CBX5*, and histone *H1-0*.

The conceptus-derived miRNAs, especially those in the trophoblast lineages, do not function in isolation. Endometrial studies demonstrate that the maternal epithelium and stroma utilize miRNAs to regulate uterine receptivity and communicate with the conceptus (Kaczmarek et al., 2020). Endometrial miRNA expressions are dynamic as there are substantial changes miRNA abundance during pregnancy (Su et al., 2014). Previous authors have demonstrated there’s a substantial overlap in miRNA expression between the trophectoderm and endometrium around gestational day 20 (Bidarimath et al., 2015; Wessels et al., 2013). A superficial comparison of our sequencing data to miRNA microarrays of day 15 endometrial tissue, reported by Su et al., 2014, revealed interesting overlaps in miRNA expression between the endometrium and conceptus. MicroRNAs unique to the ED (*ssc-mir-181d*, *ssc-mir-92b*, and *ssc-mir-708*) and TEM/TB (*ssc-mir-30b*, *ssc-mir-31*, and *ssc-mir-149*) are abundant throughout the endometrium during peri-implantation (Su et al., 2014). A major component of fetal-maternal communication during this period is the secretion of extracellular vesicles (EVs) by the endometrium and conceptus. Extracellular vesicles are a compelling mechanism through which the layer-specific miRNAs identified in the present study could act beyond the conceptus. In pigs, EVs have been identified at the fetal-maternal interface as early as day 12 of pregnancy (Szuszkiewicz et al., 2022). Due to the non-invasive nature of the porcine conceptus, EVs are a critical mechanism which proteins, metabolites, mRNAs, and microRNAs can be exchanged between the endometrium and conceptus. Trophectoderm-derived EVs have been demonstrated to stimulate the proliferation of maternal endothelial cells through the actions of *ssc-mir-126*, *ssc-mir-296*, *ssc-mir-16*, and *ssc-mir-17* (Bidarimath et al., 2017). Likewise, miRNAs from maternal endometrium have stimulated trophoblast proliferation and migration (Hu et al., 2022; Hua et al., 2022). It is not clear whether the conceptus and endometrium contribute to the production of intrauterine EVs (Hu et al., 2022; Szuszkiewicz et al., 2022), although microRNAs that are found in the conceptus and endometrium (such as *ssc-mir-181d*, *ssc-mir-92b, ssc-mir-30b*, *ssc-mir-31*, and *ssc-mir-149*) have been identified in intrauterine EVs (Hua et al., 2021). The let-7 family is the most investigated group of miRNAs involved in regulation of peri-implantation and most members have been identified in EVs (Hua et al., 2021). Studies in mice have revealed that *mmu-let-7a* and *mmu-let-7b* decrease the expression of *MUC1*, which functions as a barrier to implantation, during early pregnancy (Inyawilert et al., 2015). Suppression of the Wnt signaling pathway by *mmu-let-7a* and *mmu-let-7g* has been observed in the endometrium (Li et al., 2020). Interestingly, in cattle, expression endometrial let-7 family members are protected by trophoblast-derived EVs. Zhao et al., 2018, demonstrated that *bta-mir-499* targeted an RNA-binding protein, *LIN28B*, which is an inhibitor of the let-7 family. Endometrial expression of *bta-let-7a* and *bta-let-7c* increased when treated with *bta-mir-499* containing EVs (Zhao et al., 2018). When integrated with our findings, EV-derived miRNAs may function as a bidirectional mechanism to coordinate conceptus and endometrial differentiation and function. Further investigation into these shared miRNA repertoires is required to elucidate the complex regulatory environment that exists during peri-implantation.

While powerful, a key limitation of the current analysis is the reliance on conserved miRNA-target predictions. The TargetScan algorithms were primarily developed on human and mouse targeting pairs (McGeary et al., 2019)). These tools prioritize evolutionary conservation of seed sequences and flanking regions across species, an approach that works well for broadly shared miRNAs but systematically excludes interactions unique to less-studied mammals. Consequently, many pig specific miRNA-target interactions are missed. Because numerous porcine miRNAs lack orthologues to other mammals, large portions of the regulatory network remain unannotated, leaving critical gaps in our understanding of post-transcriptional control. We identified 13 differentially expressed miRNAs between the conceptus layers that are porcine specific. Their presence at this stage suggests they influence trophoblast expansion, cell-fate decisions, and fetal-maternal crosstalk that may not be conserved in other species. A minority of these miRNAs have experimentally validated targets. For example, *ssc-mir-7134* has been implicated in the regulation of adipogenesis; it targets the *MARK4* gene which activates JNK1 pathway and blocks p38MAPK signaling (Feng et al., 2014; Wang et al., 2017). Another report found *ssc-mir-7139* targets *BCL2* to initiate apoptotic signaling to attenuate viral replication (Wang et al., 2024). These observations underscore the need for species-tailored target-predictions for swine. They are a major food-animal species whose reproductive efficiency directly affects agriculture productivity. Additionally, there is a growing utilization of swine in biomedicine. Addressing the disparity in porcine miRNA-target predictions would increase confidence in our analysis pipeline and refine our predictions.

To summarize, the porcine conceptus undergoes rapid morphological remodeling that drives fetal development while mediating attachment at the fetal-maternal interface. The present study provides critical insights into the regulatory dynamics of conceptus-derived miRNAs during this dynamic period. By integrating bulk RNA and small RNA sequencing from anatomically distinct conceptus layers, we identified thousands of candidate microRNA-mRNA relationships across the conceptus layers. In particular, distinct microRNA-mRNA networks correspond to the developmental specialization of the embryonic disc and extraembryonic membranes were identified. Bioinformatic analysis also unraveled the function of microRNAs as lineage-specific filters; targeting distinct cohorts of transcripts, pathways, and processes which reinforce the functional divergence of the embryonic and extraembryonic layers.

## Acknowledgements and Funding

Sequencing service was provided by the Genomics Technology Core (RRID:SCR_017778) at the University of Missouri. Cleaning, quality check, and genomic mapping of the raw data was provided by the Bioinformatics and Analytics Core at the University of Missouri; the authors would like to thank Hong An and Mary York for assisting us with raw data processing. The authors would like to acknowledge Melissa Samuel, Kaylynn Monarch, and Emily Eitel for their assistance in pig care and conceptus collections. We would like to provide a special thank you to Dr. Rodney Geisert for his advice regarding collection techniques and expertise in peri-implantation development. Lastly, we would like to thank the National Swine Resource and Research Center (NSRRC) for distributing semen from a transgenic GFP boar (RRID:NSRRC_0016).

## Data Availability Statement

The RNA and miRNA sequencing data generated in this study are deposited in the NCBI’s Gene Expression Omnibus (GEO, http://www.ncbi.nlm.nih.gov/geo/) under the accession numbers GSE337959 and GSE338163.

## Author Contributions

TM and KL contributed to experiment conceptualization and design. TM was responsible for conceptus collections and dissections. TM and WG performed the bioinformatic analysis and generated figures. TM interpreted the results and drafted the manuscript. KL and JD supervised execution of animal experiments and bioinformatic analysis, respectively.

## Abbreviations

3’-UTR: three prime untranslated region;
5’-UTR: five prime untranslated region;
β: slope of regression line;
ρ: spearman’s rank correlation coefficient;
AI: artificial insemination;
DNA: deoxyribonucleic acid;
D14: day 14 of pregnancy;
D16: day 16 of pregnancy;
ED: embryonic disc;
GFP: Green Fluorescent Protein,
GO: Gene Ontology;
GSEA: Gene Set Enrichment Analysis;
KEGG: Kyoto Encyclopedia of Genes and Genomes;
miRNA: microRNA;
mRNA: messenger RNA;
ORA: Over-Representation Analysis;
PBS: phosphate buffered saline;
PCR: polymerase chain reaction;
RNA: ribonucleic acid;
TB: trophoblast;
TEM: trilaminar extraembryonic membranes;
VST: variance stabilizing transformation.

